# The mammary sympathetic niche coordinates epithelial and stromal progenitor fate during hormone-driven regeneration

**DOI:** 10.64898/2026.12.03.771188

**Authors:** Subhajit Maity, Dev R. Patel, Sami M. Frascoli, Purna A. Joshi

## Abstract

Sympathetic nerves (SN) innervate the stromal microenvironment of the mammary gland, where their patterning undergoes dynamic changes during distinct mammary growth stages such as puberty and pregnancy. To define the functional importance of this sympathetic innervation *in situ*, we locally ablated SN fibers via pharmacological sympathectomy in mice during sex hormone-driven alveologenesis, a hormone-dependent program of adult mammary epithelial regeneration. We found that local SN ablation disrupted alveolar morphogenesis and hampered the clonogenicity of mammary luminal, basal epithelial, and PDGFRα^+^ stromal progenitors. Denervation was accompanied by downregulation of CREB signaling in β2-adrenergic receptor-expressing epithelial and stromal lineages. In genetic lineage tracing models, denervation limited Sox9^+^ luminal and Keratin5^+^ basal progenitor expansion, and impaired PDGFRα^+^ stromal progenitor contribution to the epithelial compartment. Collectively, these findings identify peripheral sympathetic nerves as a local instructive niche element coordinating the fate of multiple tissue-resident progenitors during epithelial regeneration.

## Introduction

The primary function of the mammary gland is to produce milk. However, it is impractical and biologically redundant to produce milk consistently. To regulate appropriate production of milk exclusively during pregnancy and lactation, the mammary gland utilizes a regenerative program to produce milk-secreting lobuloalveolar structures and prepare for milk production only when necessary and then deconstruct these alveoli following weaning of the young (1,2). During alveologenesis, the epithelial remodeling of the ductal network is a highly coordinated process that is primarily driven by the hormones estrogen, progesterone, and prolactin (1,2). Systemic exposure to these hormones during pregnancy stimulates tissue-resident stem/progenitor cells (3,4). Specifically, hormone-sensing progenitor cells (hormone receptor-positive or HR^+^ cells) undergo transcriptional changes in response to hormone surges and secrete growth factors that influence non-hormone-sensing alveolar progenitor cells (hormone-receptor negative or HR^-^ cells) (3,4,5,6). Subsequently, these alveolar progenitors expand, differentiate, and give rise to lobuloalveolar structures in the mammary gland (2,7).

In previous studies, our group and others (8,9) have established that a sympathetic neural niche is a prominent feature of the mammary gland. Sympathetic nerves dynamically and intricately innervate the mammary microenvironment during key stages of epithelial remodeling, such as at the onset of puberty and pregnancy. During alveologenesis, estrogen and progesterone induce high sympathetic innervation, mediated by paracrine neurotrophic signaling exerted by hormone-sensing luminal epithelial cells (8). While a previous study involving systemic sympathetic ablation reported consequential defects in alveologenesis, primarily attributed to a decrease in rare PROCR^+^ basal stem cells (9), the mammary gland is home to other epithelial and stromal progenitors that jointly contribute to epithelial regeneration (2,7,10). Hence, it is important to understand the function of local sympathetic neurons in modulating diverse progenitor pools and their potency during alveologenesis.

Here, to avoid systemic effects of global sympathetic nerve ablation, we implemented a local pharmacological sympathectomy protocol to interrogate sympathetic control of mammary tissue progenitors. Following local sympathectomy, we find that mammary epithelial alveologenesis is perturbed, accompanied by a dramatic reduction in luminal, basal, as well as PDGFRα^+^ stromal populations. Importantly, local sympathectomy diminishes progenitor capacity in epithelial and stromal mammary subsets, that also express β2-adrenergic receptor and are thus sympathetic-sensing. At the molecular level, CREB signaling is hampered in mammary tissue upon local denervation. When spatially resolved, CREB activation is observed to be attenuated across luminal, basal and stromal cell lineages. *In vivo* lineage tracing of luminal, basal, and PDGFRα^+^ stromal lineages revealed their strikingly altered expansion and differentiation potential due to a lack of a local sympathetic activity. Collectively, our findings underscore the local sympathetic neural niche as an essential regulator of cell fate across diverse tissue-resident progenitors that contribute to mammary lobuloalveologenesis.

## Results

### Local sympathetic nerve ablation impairs lobuloalveologenesis and affects diverse mammary cell lineages

First, we asked whether local ablation of sympathetic nerves influences mammary alveologenesis. To this end, we used exogenous hormone-mediated alveologenesis as a model because it mimics pregnancy-mediated changes in the mammary gland as previously described (3,8) combined with a pharmacological sympathectomy approach **(Figure 1A)**. Specifically, we subcutaneously implanted a slow-release pellet that releases 17β-estradiol and progesterone in wild-type female mice over 14 days. At the time of hormone implantation, we also surgically accessed the mammary glands through the ventral side and orthotopically injected 6-hydroxydopamine (6-OHDA), a potent neurotoxin that is structurally similar to dopamine and thus taken up by sympathetic neurons via their dopamine transporter. Once internalized in the sympathetic neural cytoplasm, 6-OHDA generates reactive oxygen species that induce apoptosis in sympathetic neurons, selectively ablating them in the mammary microenvironment (11,12,13,14). Control groups included non-sympathectomized, hormone pellet-implanted mice receiving vehicle injections, and non-hormone treated mice. Following mammary tissue isolation and analysis, sex hormone treatment resulted in the formation of alveolar structures as expected compared to untreated controls analyzed at the resting estrus stage of the estrous cycle **(Figure 1B)**, recapitulating a regenerative state akin to pregnancy in the mammary gland. After selective ablation of sympathetic neurons during sex hormone exposure, we observed a striking disruption of mammary alveologenesis (**Figure 1B, EP+6-OHDA panel**) when compared to their non-sympathectomized, hormone-treated controls.

**Figure 1.**
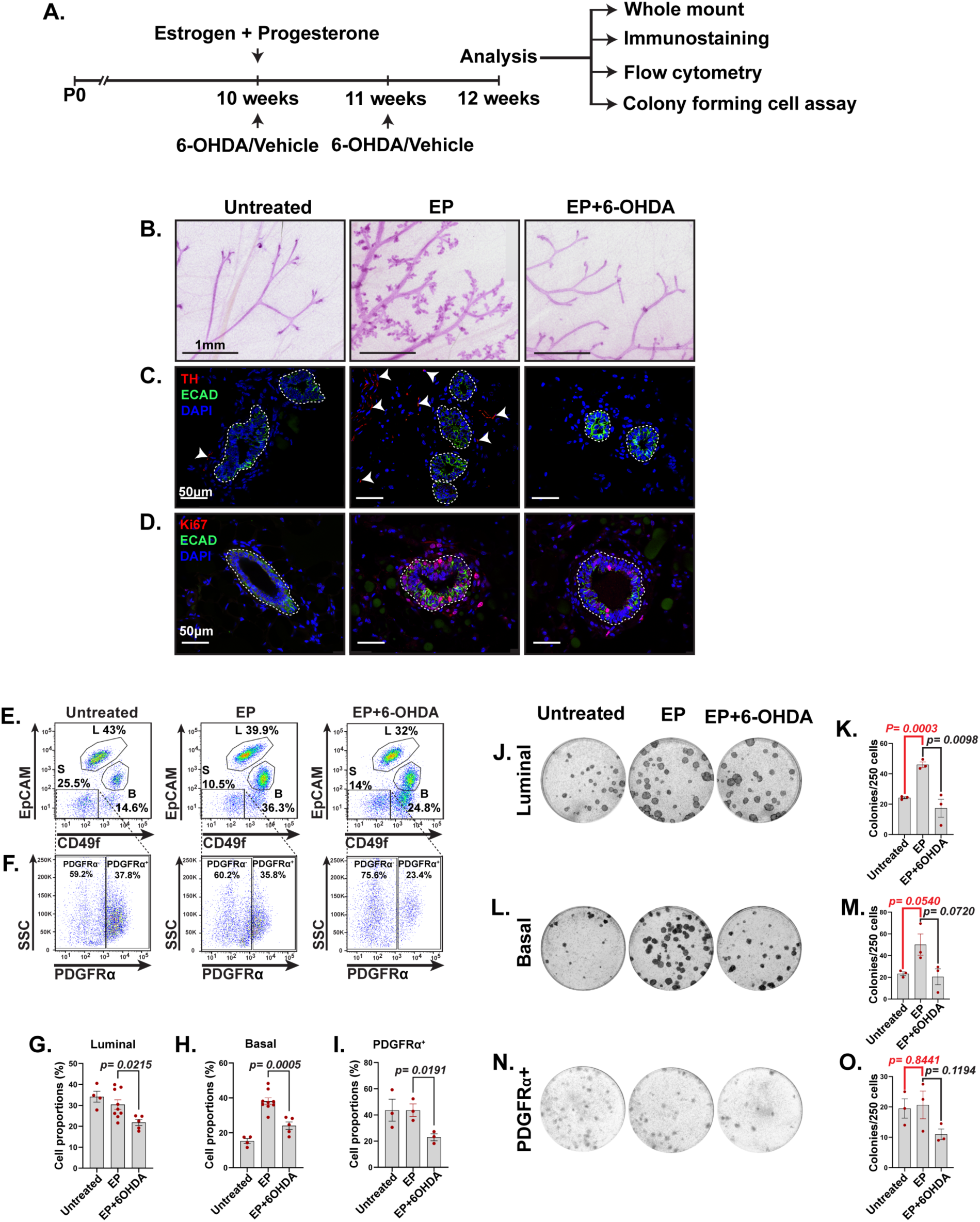
Local sympathetic nerves are required for sustaining progenitors within distinct mammary tissue compartments during sex hormone-driven mammary alveologenesis. (A) Schematic representation of experimental methodology to perform hormone treatment, local sympathectomy, and downstream analysis. (B) Carmine alum-stained whole mounts showing epithelial branching and alveolar distribution across experimental groups: untreated, hormone-treated (estrogen and progesterone), and hormone-treated and locally sympathectomized mouse mammary glands. (C) Immunofluorescence staining of mammary gland sections with Tyrosine Hydroxylase (TH, sympathetic nerve marker), E-cadherin (ECAD, epithelial marker), and DAPI (nuclear marker). (D) Immunofluorescence staining of mammary gland sections with Ki67 (proliferation marker), E-cadherin and DAPI. (E-I) Representative flow cytometry plots of mammary cell distributions across various experimental groups depicting luminal (untreated n = 4, EP-treated n = 9, EP-6-OHDA-treated n = 5), basal (untreated n = 4, EP-treated n = 9, EP-6-OHDA-treated n = 5) and PDGFRα^+^ stromal cell (untreated n = 3, EP-treated n = 3, EP-6-OHDA-treated n = 3) populations. Representative images of colony forming cell assays of (J, K) luminal (untreated n = 3, EP-treated n = 3, EP-6-OHDA-treated n = 3), (L, M) basal (untreated n = 3, EP treated n = 3, EP-6-OHDA-treated n = 3), and (N, O) PDGFRα^+^ stromal cell fractions (untreated n = 3, EP-treated n = 3, EP-6-OHDA treated n = 3). Data represent mean ± s.e.m. Statistical analysis between two groups (EP and EP-6-OHDA) was performed using Student’s t-test.

To verify mammary tissues were effectively denervated, we immunostained tissue sections with a Tyrosine Hydroxylase (TH) antibody that specifically marks sympathetic neurons. As we have observed before (8), sex hormone-induced alveologenesis was accompanied by greater sympathetic innervation as compared to untreated controls. In contrast, orthotopic 6-OHDA administration successfully ablated sympathetic neurons within mammary tissue, as evident by the absence of TH^+^ neurons (**Figure 1C**). Next, we asked how local sympathectomy changes the cellular dynamics of distinct mammary cell subpopulations. We performed flow cytometry analysis to examine the distribution of mammary epithelial and stromal cell compartments (**Figure 1E, 1F**). Upon local sympathectomy, we found that proportions of luminal (Live CD45^-^Ter119^-^CD31^-^EpCAM^hi^ CD49f^lo^), basal (Live CD45^-^Ter119^-^CD31^-^EpCAM^lo^ CD49f^hi^), and PDGFRα^+^ stromal (Live CD45^-^Ter119^-^CD31^-^EpCAM^-^CD49f^-^PDGFRα+) populations were reduced as compared to their non-sympathectomized hormone-treated controls (**Figure 1G, 1H, 1I**). Next, we tested whether lack of sympathetic nerves in the mammary microenvironment affects the functional capacity of progenitors in each of these cellular compartments by performing colony-forming cell assays on fluorescence-activated cell sorting (FACS)-isolated populations. Interestingly, we observed that sympathetic denervation diminished the colony-forming capacity, and thus progenitor activity, of the luminal subset significantly (**Figure 1J, 1K**), with a decreased trend in colonies from basal (**Figure 1L, 1M**) and PDGFRα^+^ stromal (**Figure 1N, 1O**) fractions, compared to non-sympathectomized controls. Together, these data suggest that local sympathetic nerves are crucial in the mammary gland for sustaining progenitor activity in response to hormones within mammary epithelial and stromal subsets, thus promoting alveolar expansion.

### Adrenergic receptor β2 is enriched in mammary lineages during alveologenesis

Since lack of sympathetic neurons leads to perturbed mammary gland regeneration, we next sought to understand how sympathetic signals may influence mammary lineages. Norepinephrine is a well-known neurotransmitter that is primarily secreted by peripheral sympathetic nerve terminals, especially in adipose tissues (15). Hence, we reasoned that sympathetic nerve terminals in the mammary microenvironment may secrete norepinephrine as a local signal, which is then likely received by its cognate adrenergic receptors on mammary cells. Given that the adrenergic receptor family has nine receptors (16), we evaluated the presence of adrenergic receptors on mammary cells, and asked which receptors are enriched during alveologenesis. We analyzed multiple previously published single-cell RNA sequencing datasets (GEO: GSE106273, GSE 164017) that included transcriptomic information on mammary cells isolated during pregnancy-induced alveologenesis. We found that among all the adrenergic receptors, adrenergic receptor β2 (*Adrb2)* is most enriched in diverse mammary cellular subtypes during alveolar regeneration (**Figure 2A-B, Supplementary Figure 3,4**). To validate this observation at the protein level, we immunostained hormone-treated mammary gland tissue sections with an antibody targeting ADRB2 along with luminal (Keratin18), basal (Keratin5), or stromal (PDGFRα) markers. As expected, ADRB2 was present in luminal, basal, and PDGFRα^+^ stromal cells as evidenced by K18^+^ADRB2^+^ (**Figure 2C**), K5^+^ADRB2^+^ (**Figure 2D**), and PDGFRα^+^ADRB2^+^ (**Figure 2E**) cells. These data show that ADRB2 is expressed in epithelial and stromal lineages in the mammary gland during the regenerative phase of alveologenesis, indicating their capacity for sensing sympathetic stimuli.

**Figure 2.**
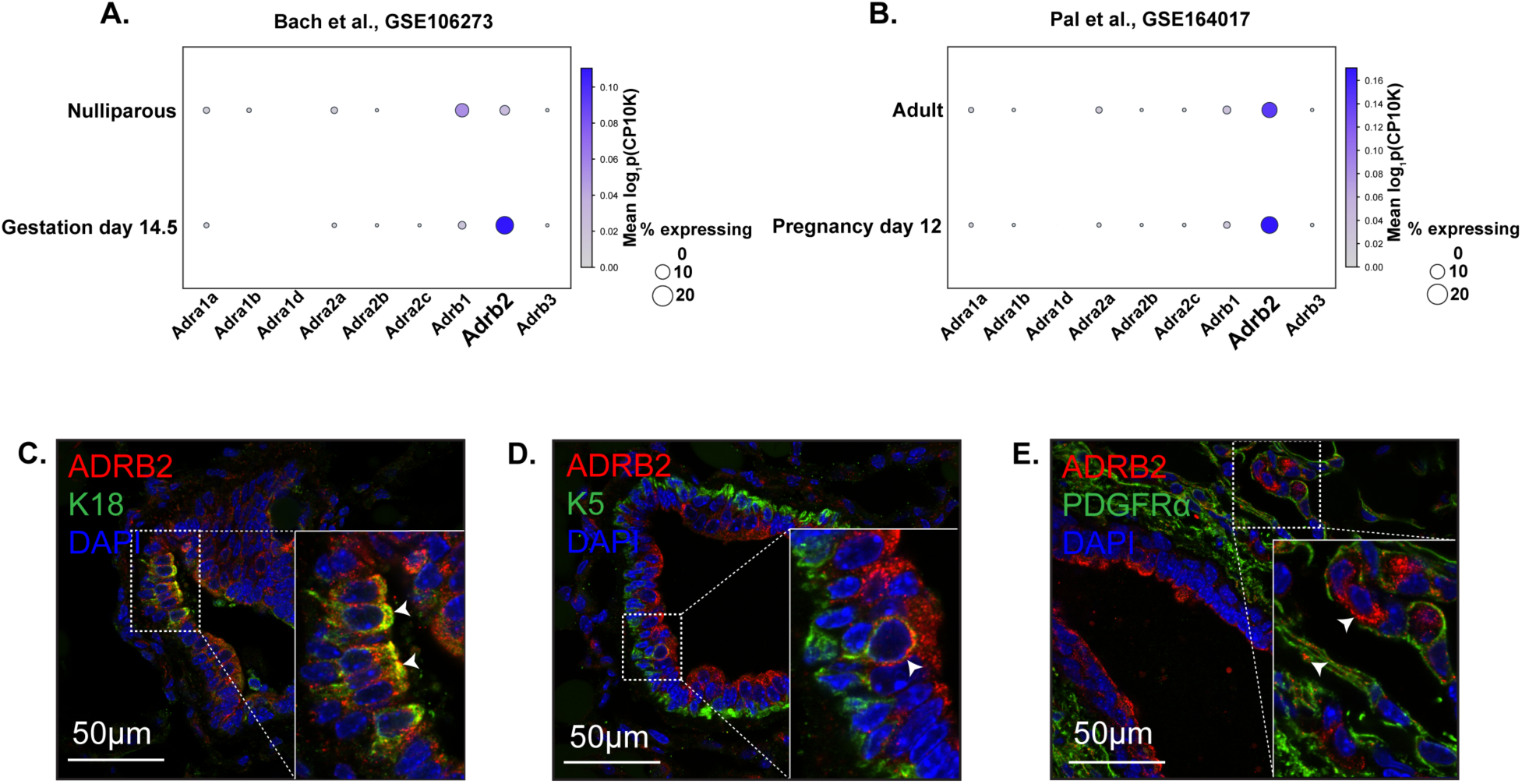
Sympathetic-sensing cells are present in epithelial and stromal layers in the regenerating mammary gland. **(A, B)** Reanalyzed data from GSE106273 and GSE164017 showing the expression pattern of all adrenergic receptors in nulliparous and adult mice compared to pregnancy. **(C-E)** Mammary gland tissue sections derived from sex hormone-treated mice following alveologenesis were stained with antibodies targeting ADRB2 and **(C)** luminal marker K18**, (D)** basal marker K5, and **(D)** PDGFRα^+^ stromal marker. Protein level observations with immunofluorescent staining are representative of at least 3 mice.

### Sympathetic denervation alters CREB signaling in mammary cell lineages

ADRB2 is a Gαs coupled receptor that can activate the downstream cAMP-PKA-CREB signaling axis (17). CREB signaling has been implicated in regulating stem and progenitor cell function in various tissues. In the intestine, conditional *Creb* deletion reduces organoid-forming capacity of isolated crypt fractions containing intestinal stem and progenitor cells (18). In skeletal muscle, CREB inhibition in Pax7-lineage satellite cells impairs their expansion following injury, reduces the stem cell pool, and compromises tissue regeneration (19). In the lung, *Creb1* deficiency leads to persistence of SOX9^+^ progenitor-like cells and reduced differentiated alveolar epithelial populations during development (20). In the mammary gland, CREB genomic occupancy has been demonstrated during early lactation, although its functional role in alveolar regeneration is not known (21). Hence, we assessed whether CREB signaling is a potential downstream transcriptional mediator of sympathetic signals supporting mammary progenitor cells involved in alveologenesis. Harvested mammary tissues from sympathectomized, hormone-stimulated female mice and controls were processed to extract total protein for Western blot analysis. We detected that phosphorylation levels of CREB (p-CREB) were significantly decreased in sympathectomized mammary tissues as compared to their hormone-treated non-sympathectomized controls (**Figure 3A, 3B**).

**Figure 3.**
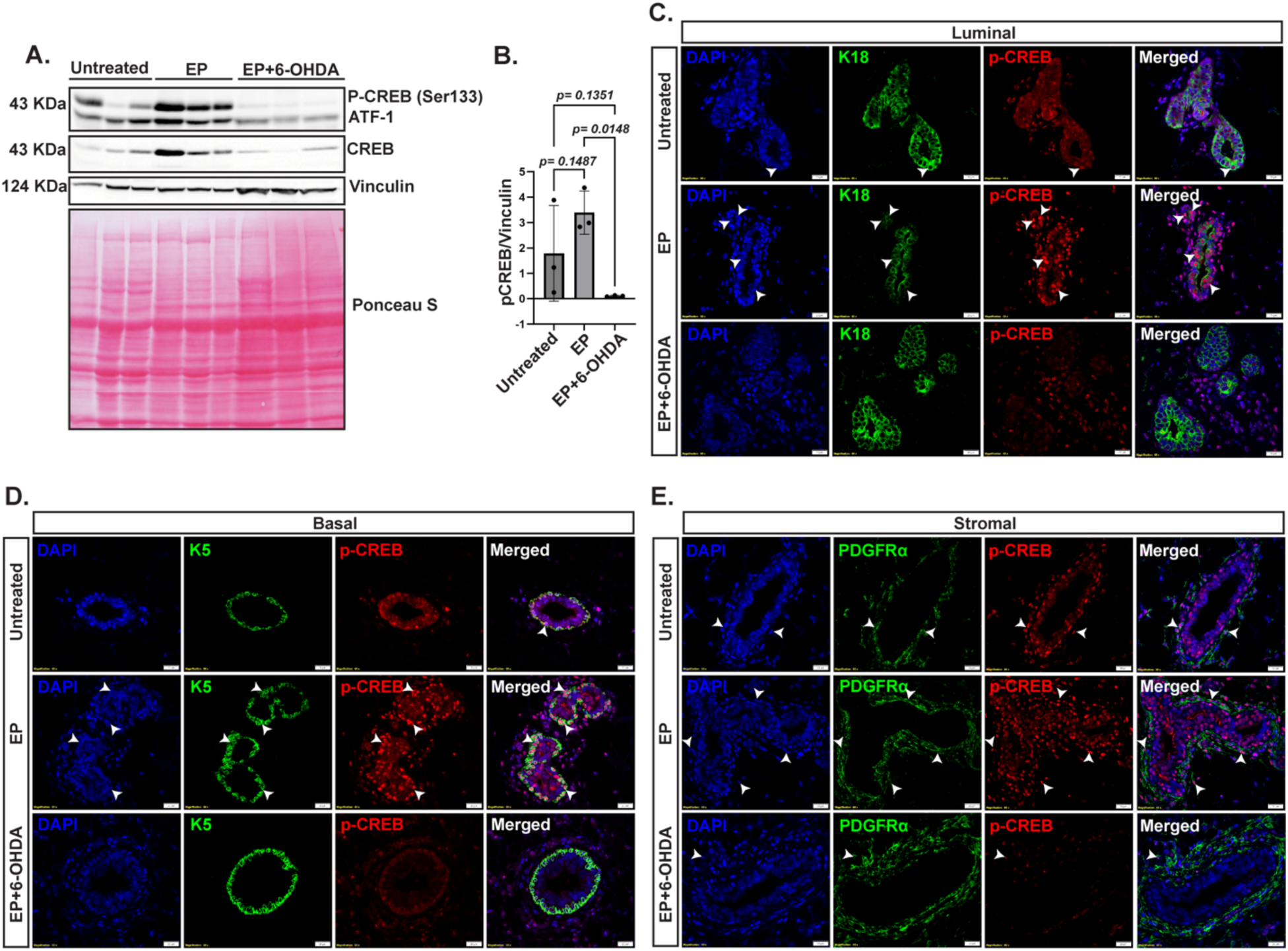
Sympathetic loss hinders CREB activation in mammary epithelial and stromal cell lineages. **(A, B)** Western blot analysis of p-CREB protein levels in untreated, hormone-treated, and hormone-treated sympathectomized mice, compared to the loading control, vinculin. Immunofluorescence staining of **(C)** luminal marker K18 along with p-CREB and DAPI, **(D)** basal marker K18 along with p-CREB and DAPI, and **(E)** PDGFRα^+^ stromal marker along with p-CREB and DAPI, in untreated, hormone-treated, and hormone-treated sympathectomized mammary glands. Data is representative of at least n=3 mice. Scale bars = 20 μm.

We next analyzed the spatial distribution of CREB activity in mammary cellular compartments with co-immunostaining using a p-CREB antibody along with either a luminal (K18), basal (K5), or stromal (PDGFRα^+^) marker. While nuclear p-CREB (activated) levels were increased following hormone treatment in non-sympathectomized controls compared to untreated controls, we detected markedly lower p-CREB in mammary luminal (**Figure 3C**), basal (**Figure 3D**), and PDGFRα^+^ stromal (**Figure 3E**) cell populations following local sympathectomy. These observations show that sympathetic nerves mediate CREB activation in mammary epithelial and stromal compartments downstream of the ADRB2 signaling axis during hormone-driven alveolar regeneration, positioning CREB as a nexus that relays sympathetic signals in mammary progenitor cells.

### The fate of multiple tissue-resident progenitors is hindered in the absence of sympathetic innervation

Given the diminished clonogenic capacity of diverse mammary tissue-resident progenitor cells following local sympathectomy (**Figure 1J-O**), and the localization of sympathetic-sensing ADRB2 receptors on these cell types (**Figure 2A-E**), we interrogated whether sympathetic cues govern the fate of these progenitor cells. To map the fate of distinct progenitors, we performed *in vivo* lineage tracing for luminal progenitors using *Sox9 CreER^T2^ Rosa^mTmG^* (22) (**Figure 4A**), for basal progenitors using *K5 CreER^T2^ Rosa^mTmG^* (23) (**Figure 4B**), and for stromal progenitors using *PDGFRα CreER^T2^ Rosa^mTmG^* (10) (**Figure 4C**) mouse models. These are tamoxifen-inducible lineage tracing models and, when induced with intraperitoneal injection of 4-hydroxytamoxifen (TAM), labeled progenitors and their subsequent daughter cells will indelibly express GFP, as compared to non-lineage and non-labeled counterparts, which will remain tdTomato^+^. In short-trace experiments 24 hours post-TAM induction, Sox9^+^ luminal progenitors (**Figure 4D**), K5^+^ basal progenitors (**Figure 4E**), and PDGFRα^+^ stromal progenitors (**Figure 4F**) were GFP-labeled in their corresponding lineage tracing model, confirming the specificity of initial labeling.

**Figure 4:**
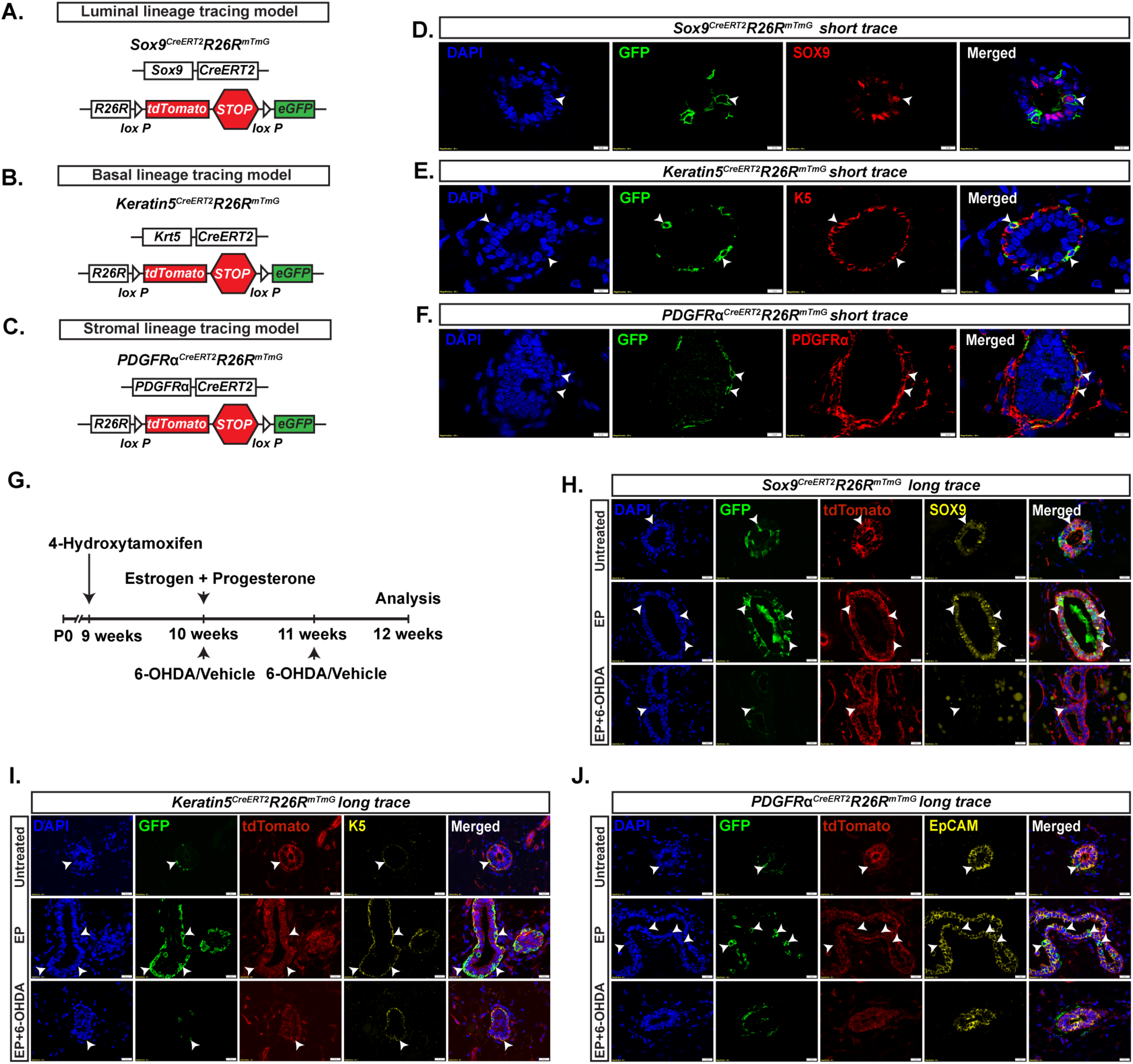
Lineage tracing reveals sympathetic regulation of diverse progenitors *in vivo*. Schematic representation of lineage tracing models for (**A**) Sox9^+^ luminal progenitors, **(B)** K5^+^ basal progenitors, and **(C)** PDGFRα^+^ stromal progenitors. Immunofluorescence staining of mammary tissue sections from **(D)** Sox9^+^ **(E)** K5^+^ and **(F)** PDGFRα^+^ lineage tracing mice 24 hours post-induction with 4-hydroxytamoxifen for GFP and lineage markers. **(G)** Long trace experimental regimen following Cre induction, involving sex hormone-induced alveologenesis with or without 6-hydroxydopamine-mediated local pharmacological sympathectomy. Alterations in **(H)** luminal, **(I)** basal and **(J)** stromal progenitor cell fate during alveologenesis were observed following local sympathectomy. Scale bars = 20 μm.

We then examined GFP-labeled cells in these distinct lineages over a long trace following TAM induction and sex hormone stimulation with or without local sympathectomy to elucidate sympathetic effects on progenitor cell fate (**Figure 4G**). As anticipated, hormone stimulation in controls led to increased GFP-labeled luminal progeny in *Sox9 CreER^T2^ Rosa^mTmG^* mice, which either remained Sox9^+^ or differentiated into Sox9^-^ luminal cells (**Figure 4H**), and increased GFP-labeled K5^+^ progeny in *K5 CreER^T2^ Rosa^mTmG^* (**Figure 4I**) compared to untreated controls. Notably, we found that luminal (**Figure 4H**) and basal (**Figure 4I**) progenitor activity and differentiation was severely affected by the lack of local sympathetic nerves, as evident by the abrogated expansion of GFP-labeled cells compared to their non-sympathectomized controls. Previously, PDGFRα^+^ stromal progenitors were demonstrated to generate mammary epithelial cells via a mesenchymal-to-epithelial transition (MET) process during lobuloalveologenesis (10). Interestingly, we found that PDGFRα^+^ stromal progenitor MET and contribution to epithelial lobuloalveoli were also prominently reduced in denervated glands during hormone-driven alveologenesis, as can be observed by the lack of GFP-labeled epithelial cells in sympathectomized tissue of hormone-treated mice as compared to controls (**Figure 4J**). Together, these data reveal that local sympathetic nerves are critically required to maintain the fate of diverse tissue-resident mammary cell progenitors that contribute to the formation of alveolar regenerative units.

## Discussion

The mammary gland is not fully developed at birth, and it experiences extensive postnatal remodeling in response to systemic reproductive hormones. This process requires highly coordinated activation, expansion, and differentiation of multiple tissue-resident progenitor populations, largely triggered by fluctuations in systemic hormones (1,2,3,4,7). However, our understanding of the role of peripheral nerves in mammary growth, regeneration, and remodeling responses is quite limited. In this study, we show that peripheral sympathetic innervation is instrumental for regulating multiple mammary tissue progenitors during sex hormone-driven alveologenesis. Local pharmacological sympathetic nerve ablation disrupted lobuloalveolar development, attenuated expansion of epithelial and stromal subsets, reduced progenitor activity within these populations in clonogenic assays, accompanied by reduced CREB signaling across these sympathetic-sensing mammary cell lineages, and disrupted progenitor cell fate *in vivo*. Collectively, these findings support a model (**Figure 5)** in which peripheral sympathetic nerves cooperate with reproductive hormones to orchestrate and sustain the fate of diverse mammary progenitors that participate in tissue remodeling.

**Figure 5:**
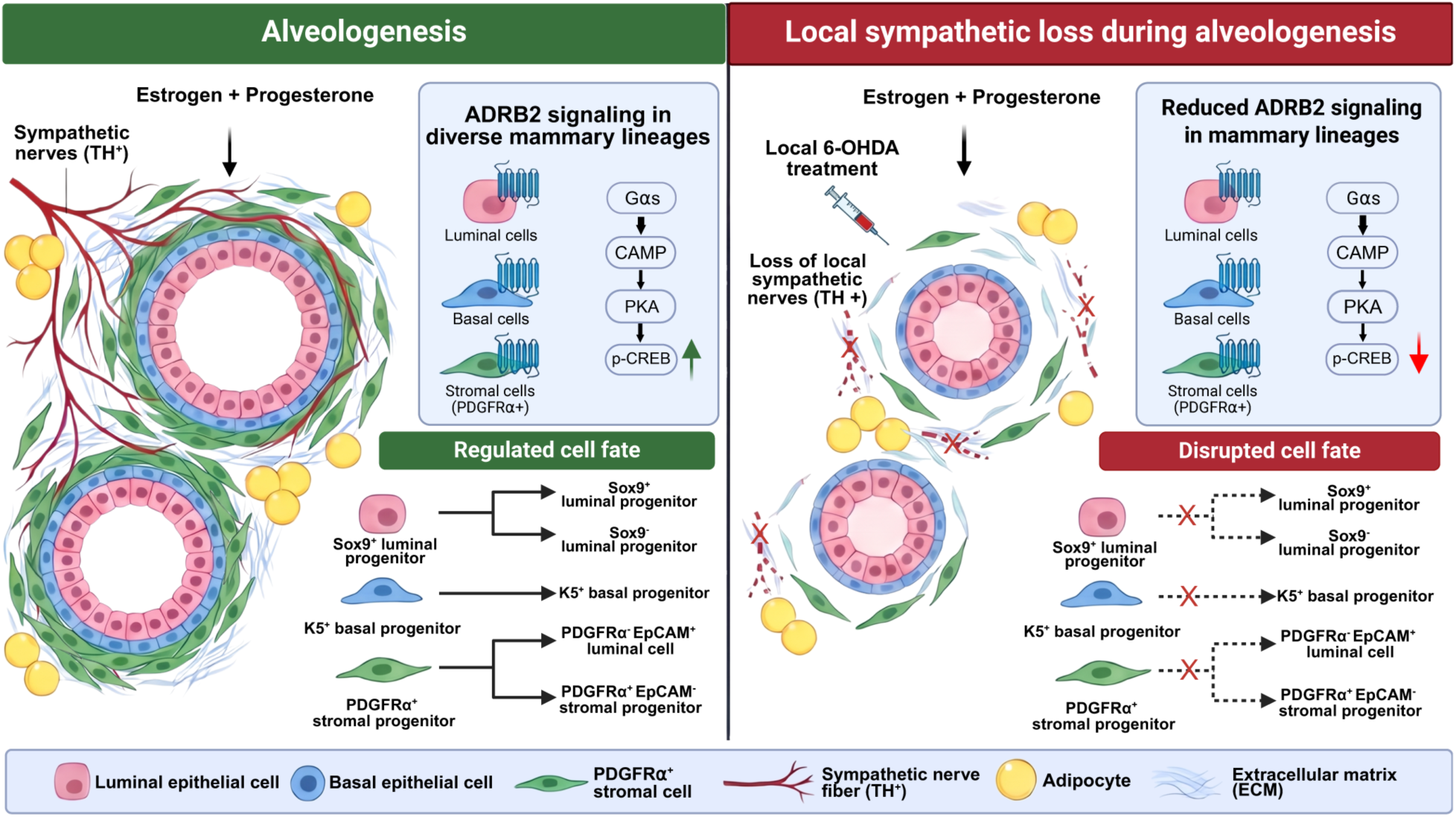
Schematic model depicting sympathetic niche-mediated effects on diverse mammary progenitors during epithelial regeneration. The sympathetic neural niche surrounding mammary epithelia influences the activity of luminal, basal, and stromal progenitors to facilitate alveolar regeneration. Lack of this neural niche following local sympathectomy affects the expansion and differentiation of these progenitors and subsequent tissue remodeling.

Emerging evidence points to peripheral sympathetic nerves as functional components of adult progenitor cell niches (24,25). One such example is the function of sympathetic neurons in the hair follicle niche, where sympathetic fibers locally release norepinephrine and exert their effects through the ADRB2 receptor to activate hair follicle stem cells (26). While our observations elucidate a similar neuron-progenitor cell crosstalk in the mammary gland, we uncover that sympathetic neurons can mediate cell fate decisions in multiple distinct progenitors found within the same tissue, thus illuminating sympathetic stimuli as master regulators of tissue regeneration. Our previously published work has demonstrated that mammary sympathetic innervation itself is dynamically regulated during periods of active postnatal growth such as puberty and pregnancy (8). Systemic treatment with exogenous estrogen and progesterone, mimicking a pregnancy state, activates a hormone-sensing, luminal epithelial cell-mediated BDNF-TrkB neurotrophic signaling program that promotes heightened sympathetic axonal branching in the mammary microenvironment (8). In light of the present study, this suggests a mutually beneficial and reciprocal interaction between peripheral sympathetic nerves and mammary cells, in which reproductive hormones first remodel the neural niche, and sympathetic nerves subsequently participate in supporting progenitor cell expansion and differentiation required for tissue growth.

Our finding that local sympathectomy alters mammary alveolar development is consistent with a previous publication that reported reduced mammary stem cell activity in a rare population of PROCR^+^ basal stem cells, and concomitant defects in mammary morphogenesis during puberty and pregnancy following systemic sympathetic ablation (**9**). Here, we ascertain that local sympathetic ablation effects are not limited to a single rare mammary basal epithelial population. Following local ablation, we observed substantial reductions in proportions of luminal, basal, and PDGFRα^+^ stromal compartments, together with their decreased *in vitro* clonogenic capacity, and *in vivo* cell expansion and differentiation. This indicates that peripheral sympathetic neural signaling participates broadly in modulating the regenerative capacity of mammary stem/progenitor cell pools.

Our data, along with analysis of existing single-cell RNA sequencing datasets, denote that adrenergic receptor ADRB2 is widely expressed across luminal, basal, and PDGFRα^+^ stromal cell populations. We detected ADRB2 expression in K18^+^ luminal, K5^+^ basal, and PDGFRα^+^ stromal populations during alveologenesis. This suggests adrenergic signaling as a potential unifying mechanistic node through which sympathetic neural signals simultaneously influence multiple mammary lineages. These observations support the possibility that mammary cells are not simply exposed indirectly to systemic sympathetic signaling and subsequent adrenergic effects, but that they possess the molecular machinery necessary to directly sense locally released sympathetic neurotransmitters. Adrenergic signaling mediated by ADRB2 has previously been linked to epithelial organization and differentiation during mammary morphogenesis (27). In three-dimensional MCF10A cultures, β-adrenergic stimulation with isoproterenol produced a greater than 20-fold increase in intracellular cAMP and promoted formation of polarized, hollow mammary acini. *In vivo*, β-adrenergic stimulation has also been reported to increase mammary epithelial branching, with evidence for interaction between adrenergic and estrogen-receptor signaling (27). Together with these prior studies, alongside our previous work showing hormone-induced sympathetic innervation (8), and importantly, findings we describe here during sex hormone-driven alveologenesis, we propose that adrenergic signaling acts in concert with reproductive hormones to relay systemic endocrine cues into local sympathetic nerve terminal-mediated effects on mammary gland regeneration.

We noted a reduction in CREB phosphorylation in total mammary tissue and across all mammary cell lineages following local sympathectomy, which provides a plausible intracellular link between local sympathetic signaling and mammary regenerative responses. Canonically, ADRB2 is coupled to Gαs, activation of adenylyl cyclase, elevation of intracellular cAMP, and activation of PKA, which can phosphorylate CREB at Ser133, facilitating CREB-dependent transcription (28,29,30,31,32). As mentioned earlier, CREB has been implicated as a functional regulator of cellular differentiation and regeneration in different peripheral tissues (18, 19, 20, 33). CREB activity has previously been detected in mammary glands during lactation day 1 where it was linked to mammary epithelial secretory function (21). In the latter study, authors performed CREB ChIP-seq in mouse mammary tissue at lactation day 1 and identified 5,230 CREB-bound genomic sites, suggesting that CREB-mediated transcriptional modulation becomes activated during early lactation (21). However, an involvement of CREB in sympathetic-mediated mammary epithelial regeneration was not previously known. Here, we pinpoint CREB signaling as a candidate downstream intracellular signaling component of the sympathetic neural niche during sex hormone-driven alveologenesis. The significant reduction in CREB phosphorylation following local sympathectomy, together with impaired progenitor activity and alveolar development, suggests that sex hormone-driven sympathetic input sustains CREB pathway activation during mammary regeneration. These observations provide a precedent, for the first time, to position CREB as a transcriptional modulator through which extracellular niche signals influence mammary progenitor activation and differentiation indispensable for epithelial morphogenesis.

Our lineage tracing experiments further suggest that local sympathetic input influences progenitor cell fate during regeneration. Loss of local sympathetic nerves in the mammary microenvironment markedly reduced expansion of Sox9^+^ luminal and K5^+^ basal epithelial lineages *in vivo*, consistent with a reduction in clonogenic potential observed *in vitro* following local sympathectomy. Intriguingly, tracing the PDGFRα^+^ stromal cell lineage revealed that local sympathectomy alters the mesenchymal-to-epithelial transition fate of stromal progenitors, reducing their contribution to epithelia during alveologenesis. These results raise the possibility that the sex hormone-induced sympathetic milieu dictates progenitor plasticity during periods of heightened mammary tissue remodeling. Rather than acting exclusively on epithelial progenitors, locally released neurotransmitter signals may coordinate epithelial and stromal progenitor function to generate the cellular architecture required for alveolar expansion. The apparent deficiency in stromal lineage plasticity upon sympathetic loss is particularly striking and suggests a role for adrenergic signaling in regulating mesenchymal-to-epithelial cell states.

Altogether, we introduce a model in which sex hormones work cooperatively with local peripheral sympathetic nerves to instruct mammary alveologenesis. Estrogen and progesterone enhance local sympathetic innervation while simultaneously inducing mammary epithelial growth (8). Increased local peripheral sympathetic nerve terminals in turn provide local adrenergic signals sensed by ADRB2-expressing mammary cell populations harboring progenitors. Loss of sympathetic nerves compromises epithelial and stromal progenitor function, culminating in defective lobuloalveolar growth. These observations position local peripheral sympathetic innervation as an active rheostat for controlling multiple mammary tissue progenitors, and underscore neural input as an additional layer of regulation through which systemic hormonal signals are translated into coordinated cellular behavior during mammary gland regeneration.

## Methods

### Mice

C57BL/6J (strain: 000664), Keratin 5-CreER^T2^ (strain: 029155), Sox9-CreER^T2^ (strain: 035092), PDGFRα-CreER^T2^ (strain: 032770), and ROSA^mTmG^ (strain: 007676) mice were procured from Jackson Laboratories and housed on a 12-hour light and 12-hour dark cycle with food and water ad libitum. Untreated female mice were screened to confirm that they were at the resting estrus stage of the cycle by vaginal cytology before analysis. Subsequently, animals were randomly assigned to control and experimental groups. All mice used in this study weighed approximately 25g at the time of euthanasia. Mice were sacrificed by CO2 gas inhalation, followed by cervical dislocation in accordance with AVMA guidelines and protocols approved by the Institutional Animal Care and Use Committee (IACUC) at The University of Texas at Dallas. All other animal procedures were approved by IACUC and performed in accordance with IACUC and ARRIVE guidelines and regulations. Neurotoxin 6-hydroxydopamine was procured and handled in accordance with the standard operating procedure approved by the Institutional Biosafety and Chemical Safety Committee (IBCC).

### Lineage tracing, hormone treatment and local sympathectomy

Adult 10-week-old wild-type C57BL/6J, or 4-hydroxytamoxifen-induced (1.25mg, single dose) Sox9-CreER^T2^ Rosa^mT/mG^, Keratin 5-CreER^T2^-Rosa^mT/mG^ and PDGFRα-CreER^T2^-Rosa^mT/mG^ lineage tracing female mice were anesthetized using isoflurane, and an incision was made between the ears and the shoulder on the dorsal side of the mouse, for subcutaneous implantation of a 14-day slow-release hormone pellet containing 17β-Estradiol (0.14mg) + Progesterone (14mg). The dorsal incision was then closed using a surgical clip, after which mice were inverted, and a surgical incision was made across the ventral midline to expose the mammary glands. Subsequently, 400 μg of 6-hydroxydopamine (6-OHDA) dissolved in vehicle (10mg/ml ascorbic acid in 0.9% NaCl) was injected bilaterally into each inguinal and thoracic mammary fat pad in a total of 4 injections of 5 µL/injection per fat pad. To maintain the mammary gland in a denervated state, mammary glands were injected again with the same dosage of 6-OHDA on day 7 after first injection and hormone pellet implantation. Hormone-treated non-sympathectomized controls were subjected to sham surgery and orthotopically injected with the same volume of vehicle. Mammary glands were harvested for analysis following 14 days of hormone treatment.

### Tissue processing, immunofluorescent staining, imaging and analysis

Harvested mammary glands were fixed with 4% paraformaldehyde for 2 hours at room temperature, followed by three washes with 1X PBS (5 minutes each) on a nutating mixer. Tissues were then cryopreserved in 30% sucrose in 1X PBS at 4°C for one week on a nutating mixer. Sucrose was replaced with a fresh solution after the first 3 days. Subsequently, tissues were embedded in Optimal Cutting Temperature (OCT) medium and frozen at −80°C. Tissue sections (10μm) were made from OCT-embedded tissues using a Leica CM1950 cryostat and stored at −80°C. Prior to staining, sections were air-dried, and hydrophobic barriers were drawn around sections using a barrier pen. Sections were then washed with 1X PBS and treated with permeabilization and blocking buffer containing 5% normal donkey serum, 1% BSA, and 0.5% Triton-X in 1X PBS for one hour at room temperature, followed by three washes with 1X PBS. Sections were subsequently stained with appropriate primary antibody cocktails, prepared in a blocking buffer containing 5% normal donkey serum and 1% BSA in 1x PBS, and incubated overnight at 4°C. The following day, primary antibodies were removed and sections were washed three times with 1X PBS and incubated with appropriate secondary antibody cocktails prepared in blocking buffer for one hour at room temperature. Sections were washed again and mounted with Fluoroshield antifade mounting media.

Alternatively, harvested fresh tissues were fixed in 4% PFA overnight at 4°C, followed by three washes in 1X PBS and storage in 70% ethanol at 4°C. Tissues were then processed using a 12-hour preset protocol in the Leica ASP300 S fully enclosed tissue processor and embedded in paraffin using the Leica ARCADIA C and H embedder. Next, 5-10μm sections were obtained using a Leica RM2235 microtome. Tissue sections were first deparaffinized in xylene for 20 minutes, followed by washes of 100% ethanol (2 washes) for three minutes each, 90% ethanol for three minutes, 70% ethanol for three minutes, and deionized water for three minutes. Next, deparaffinized and hydrated sample sections were subjected to heat-induced epitope retrieval using Tris-EDTA buffer (pH 9) at 110°C for 30 minutes. Sections were allowed to cool down for 30 minutes and washed with TBS for phospho-proteins for 5 minutes. Sections were permeabilized with 0.5% Triton-X in TBS for 5 minutes and rinsed twice with TBS. Next, to quench autofluorescence, samples were treated with 5% hydrogen peroxide for 10 minutes and rinsed twice with TBS. Sections were then blocked with 5% donkey serum, 100μg/ml saponin, 3% BSA in TBS for one hour, and rinsed with 1X TBS twice, following which appropriate primary antibodies were added and incubated overnight at 4°C. Primary antibodies were removed the next day, and sections were washed with 1x TBS 5 times. Following overnight incubation, secondary antibodies were added and incubated for an hour at room temperature. Following removal of secondary antibodies and five 1x TBS washes for 5 minutes each, sections were mounted with Fluoroshield antifade mounting media.

### Whole-mount carmine alum staining

Harvested whole mammary glands were spread on a glass slide and fixed overnight at room temperature using Carnoy’s fixative (6 parts 100% ethanol, 3 parts chloroform, and 1-part glacial acetic acid). Afterward, samples were rehydrated in a gradually decreasing concentration of ethanol (70%, 50%, 30%, 10%) twice for 15 minutes each, followed by 5 minutes of incubation in deionized water. Samples were subsequently incubated with carmine alum stain overnight at room temperature. The next day, samples were gradually dehydrated using an increasing concentration of ethanol (70%, 95%, 100%) twice for 15 minutes each. Tissues were left in xylene overnight to delipidate the tissue and mounted using Permount.

### Analysis of single-cell RNA sequencing datasets

We accessed previously published mouse mammary gland single-cell RNA-sequencing datasets GSE106273 and GSE164017 from the NCBI Gene Expression Omnibus to examine expression levels of nine adrenergic receptor genes: *Adra1a*, *Adra1b*, *Adra1d*, *Adra2a*, *Adra2b*, *Adra2c*, *Adrb1*, *Adrb2*, and *Adrb3,* in mammary cells during alveologenesis. Samples related to tumor and transformed samples were excluded to focus on physiologically relevant samples for our study. Analyses were performed in Python using pandas, NumPy, SciPy, and Matplotlib with the help of the Codex platform.

For GSE106273, we used author-provided quality control and epithelial cell annotations and excluded non-epithelial cells and doublets. Subsequently, nulliparous and gestation-day-14.5 epithelial cells were analyzed. GSE164017 included two libraries generated from adult mice (GSM4994966 and GSM5283201) and two libraries generated from adult pregnancy-day-12 mice (GSM4994969 and GSM5283203). We further normalized the raw unique molecular identifier (UMI) counts independently for each cell and normalized it to 10,000 total cell counts and log1p-transformed. Following that, we pooled libraries that represented the same reproductive condition. For each receptor, expression was presented as the mean log-normalized value, and the percentage of cells with at least one detected UMI was included. To evaluate the validity of our analysis using the Codex platform, we performed a positive control validation by reanalyzing the used datasets to generate the same published output (7). Further details about this analysis are provided in supplementary materials.

### Tissue dissociation and fluorescence-activated cell sorting

Mammary glands were isolated from adult mice and digested for 2.5 hours at 37°C in DMEM-F12 media containing 750U/ml collagenase and 250 U/ml hyaluronidase. After 2.5 hours, dissociated tissues were vortexed, and the cell suspension was washed with 1X Hanks Balanced Salt Solution (HBSS) containing 2% FBS (HF) to remove the digestion media. Next, samples were incubated with 0.8% ammonium chloride solution to lyse the red blood cells, further dissociated with 0.25% trypsin for 2 minutes, followed by 5U/ml dispase and 0.1mg/ml DNase I for 2 minutes. Digested samples were washed with HF and filtered through a 100μm strainer to acquire a single-cell suspension. For flow cytometry and sorting, cells were incubated with various antibodies to specific surface markers. A combination of PE-Cy7-conjugated anti-CD45, anti-Ter119, and anti-CD31 antibodies was used to label immune, erythrocyte, and endothelial populations for exclusion by flow cytometry. The viability dye ZombieUV was used to mark live/dead cells. Mammary epithelial and stromal cell distributions were analyzed using APC-Cy7-conjugated anti-EpCAM and APC-conjugated anti-CD49f antibodies. Luminal (ZombieUV^-^CD45^-^Ter119^-^CD31^-^EpCAM^hi^ CD49f^lo^), basal (ZombieUV^-^CD45^-^Ter119^-^CD31^-^EpCAM^lo^ CD49f^hi^) and stromal (ZombieUV^-^CD45^-^Ter119^-^CD31^-^EpCAM^-^CD49f^-^) cells were sorted using a BD FACSAria^TM^ Fusion flow cytometer.

### Colony forming cell assay

First, 6-well dishes were coated with 500μl of 67μg/ml Type I bovine collagen solution in 1X PBS for 1 hour at 37°C, followed by removal of the collagen solution and one wash with 1ml of PBS. For each cell population, 250 cells were plated along with 40,000 feeder cells (Mitomycin C-treated NIH 3T3 fibroblast cells) in each well, in two technical replicates. Epithelial colonies were allowed to grow for 7 days, and stromal colonies were allowed to grow for 10 days. Subsequently, the colonies were fixed and stained with Wright-Giemsa stain to visualize the colonies. The number of colonies was manually counted and data from biological replicates were plotted for analysis.

### Protein isolation, SDS-PAGE, and Western blot analysis

Flash-frozen mammary glands were pulverized using CellCrusher-mini. Lysis buffer containing 0.5% IGEPAL-CA630, protease, and phosphatase inhibitors in 1X TBS was added, and samples were vortexed on ice for 30 minutes. Next, lysates were ultrasonicated on ice using 10% amplitude 3 times for 5 seconds each. Subsequently, samples were centrifuged at 20,000g for 15 minutes at 4°C. Supernatants were further centrifuged at 20,000g at 4°C to remove the fat layer and purify the protein lysate. Supernatants were collected and stored at −80°C. Proteins were quantified using the BCA assay kit following the manufacturer’s protocol. Protein samples were mixed with Laemmli buffer and boiled at 37°C for 30 minutes and then centrifuged at maximum speed for 2 minutes. Following that, samples were resolved on an 8% polyacrylamide gel by SDS-PAGE and transferred to a nitrocellulose membrane using the Bio-Rad Trans-Blot Turbo transfer system. After blocking with 5% BSA for 1hour, primary antibodies were added and incubated overnight at 4°C. The next day, primary antibodies were washed off using three washes of 1X TBST for 10 minutes each. Secondary antibodies were then added and incubated for 1 hour at room temperature and washed three times with TBST. Next, blots were stained with the MCE Ultra High Sensitivity ECL kit, and chemiluminescence was visualized using the Invitrogen iBright 750 imaging system. Raw images were analyzed using Bio-Rad Image Lab software to calculate the band intensity. Normalized band intensity was plotted and analyzed using GraphPad Prism.

### Statistical analysis

All statistical analyses were performed using GraphPad Prism and reported as mean ± standard error of the mean (SEM). Each n represents data acquired from one biological replicate. Comparisons between two groups and statistical analyses were performed using Student’s t-test.

## Data availability

Previously published single-cell RNA sequencing data with accession number GSE106273 and GSE164017 have been analyzed in this study. Raw data generated in this study will be made available upon request.

## Acknowledgements

The authors would like to thank Dr. Jacob Henderson (Manager, UT Dallas FACS core) for his assistance with cell sorting and Dr. Joseph Lombardo (Manager, UT Dallas Imaging core) for his technical assistance with confocal imaging.

## Author contributions

SM and PAJ conceptualized the study. Methodology was developed by SM and PAJ. SM, DRP, and SMF carried out the study. Data collection was performed by SM, DRP, and SMF, and formal analysis was conducted by SM and DRP. SM and DRP prepared the figures. The study was supervised by PAJ. SM and PAJ wrote the manuscript.

