## Supplementary Information for "The mammary sympathetic niche coordinates epithelial and stromal progenitor fate during hormone-driven regeneration"

### Maity et al., Supplementary Figure 1

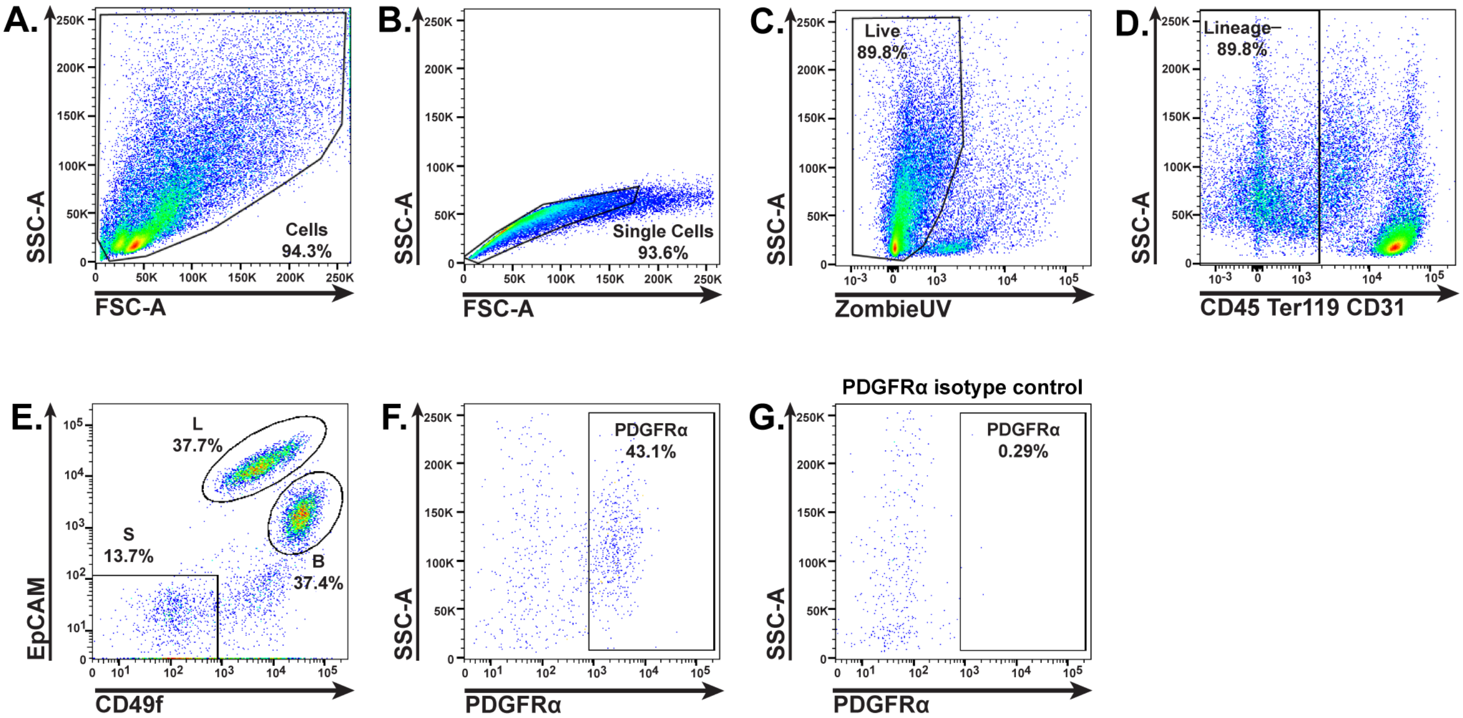



**Supplementary Figure 1: Gating strategy for flow cytometry analysis of mammary cells. (A-F)** Gating strategy to analyze various mammary tissue-resident cell populations. **(G)** Isotype control for PDGFRα antibody.

### Maity et al., Supplementary Figure 2

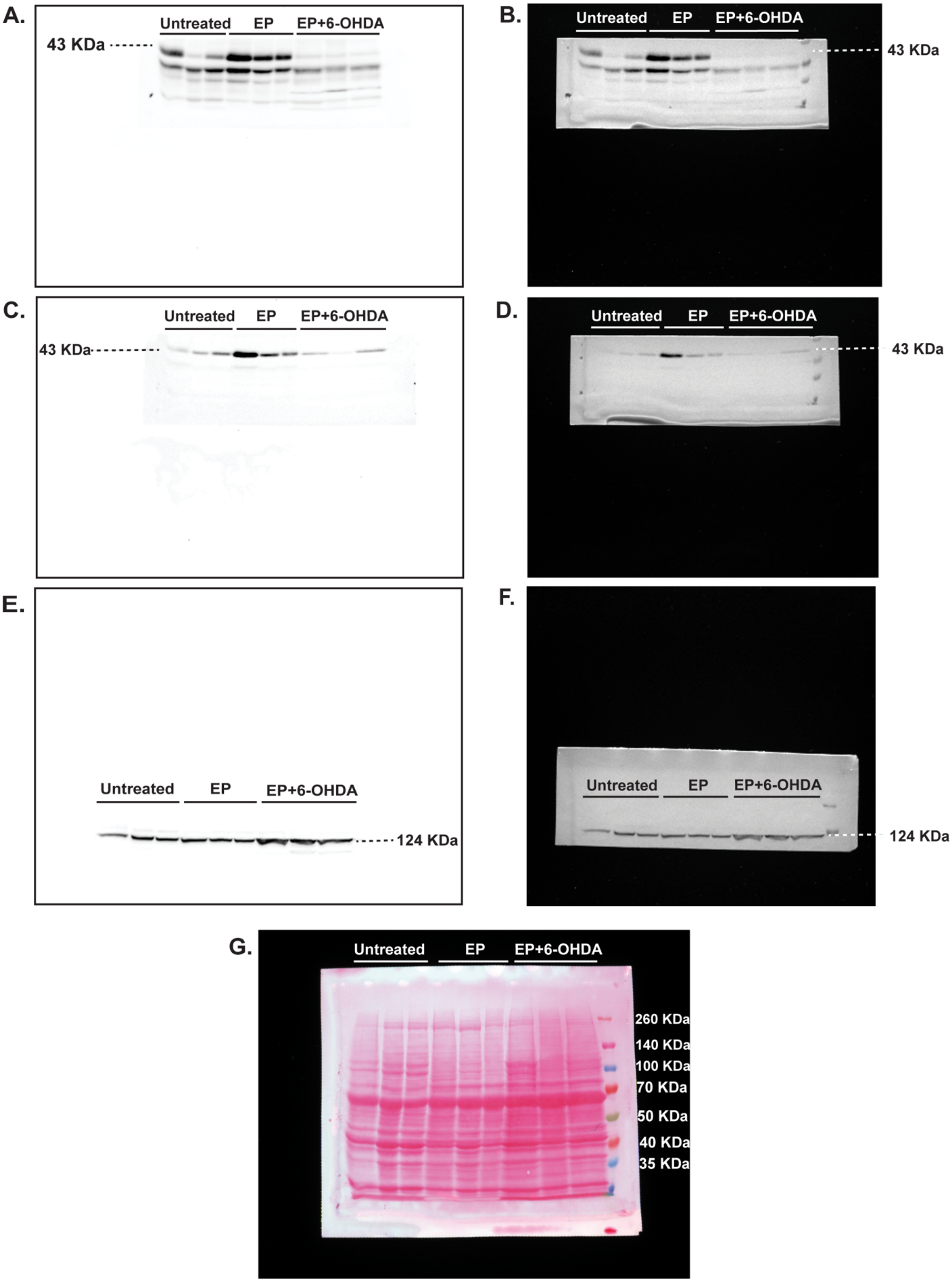

**Supplementary Figure 2: Original Western blot of phospho-CREB (Ser133) and CREB analysis**. Total protein isolated from flash-frozen mammary tissues of untreated, estrogen + progesterone (E+P)-, and E+P with 6-OHDA-treated animals was analyzed by Western blot. Membranes were cut prior to antibody probing to separately analyze proteins of different molecular weights. The lower molecular weight half of the blot was probed with phospho-CREB **(A).** The corresponding membrane overlay image of the phospho-CREB blot **(B)**. Subsequently, the blot was stripped and re-probed with CREB. **(C).** The corresponding membrane overlay image of the CREB blot **(D).** The higher molecular weight half of the membrane was probed with Vinculin as a loading control **(E).** The corresponding membrane overlay image of the vinculin blot **(F)**. Ponceau S-stained image of the blot **(G)**. Biological replicates include n= 3 for untreated, n= 3 for E+P-treated, n= 3 for E+P with 6-OHDA-treated.

### Maity et al., Supplementary Figure 3

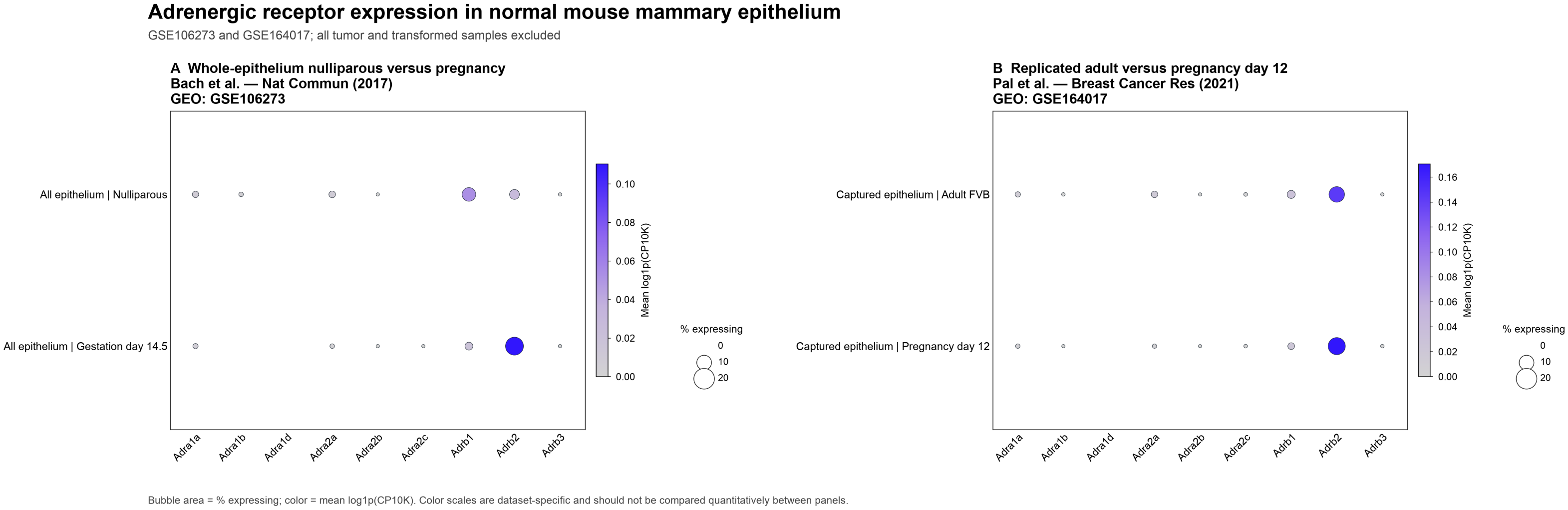


**Supplementary Figure 3: Adrenergic receptor expression pattern in published single-cell RNA sequencing datasets generated using Codex.** Adrenergic receptor expression in normal mouse mammary epithelium. **(A)** Whole-epithelium comparison of nulliparous and gestation-day-14.5 samples from C57BL/6N mice in GSE106273. **(B)** Comparison of adult FVB and pregnancy-day-12 captured epithelium in GSE164017. Bubble area represents the percentage of cells with a detected transcript, and color represents mean log1p-transformed counts per 10,000.

### Maity et al., Supplementary Figure 4

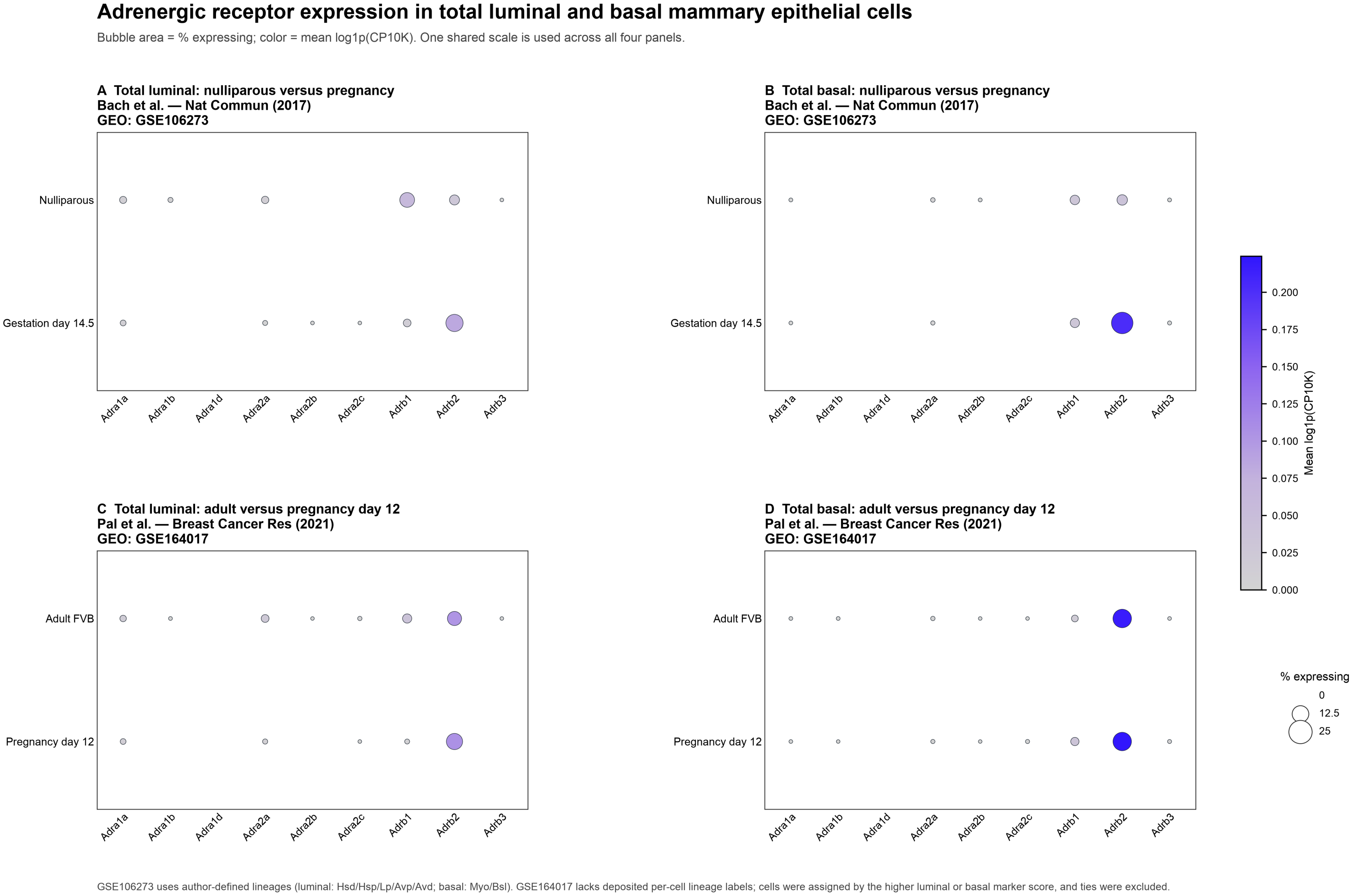



**Supplementary Figure 4: Adrenergic receptor expression pattern in published single-cell RNA sequencing datasets separated for different epithelial populations, generated using Codex.** Adrenergic receptor expression in normal mouse mammary epithelium. **(A)** Luminal and **(B)** Basal cell adrenergic receptor expression in nulliparous and gestation-day-14.5 samples from C57BL/6N mice in GSE106273. Comparison of adult FVB and pregnancy-day-12 luminal **(C)** and basal **(D)** in GSE164017. Bubble area represents the percentage of cells with a detected transcript, and color represents mean log1p-transformed counts per 10,000.
